# Arcane 2.0: Fast single cell gene expression quantification using a two-level gapped *k*-mer index

**DOI:** 10.64898/2026.12.18.775142

**Authors:** Johanna Elena Schmitz, Sven Rahmann, Jens Zentgraf

**Affiliations:** Algorithmic Bioinformatics, Saarland University, Campus E2.1, 66123 Saarbrücken, Germany; Saarbrücken Graduate School of Computer Science, Saarland Informatics Campus, 66123 Saarbrücken, Germany; Center for Bioinformatics Saar, Saarland Informatics Campus, 66123 Saarbrücken, Germany

**Keywords:** single-cell, alignment-free, spaced seeds, transcriptomics, coloured de Bruijn graph

## Abstract

**Motivation:** Single-cell RNA sequencing (scRNA-seq) allows measuring gene expression profiles of thousands of single cells in parallel. This has, for example, enabled the study of cell differentiation, cell heterogeneity and tumour progression at a large scale. The first step before any downstream analysis is to generate a cells *×* genes matrix of read counts from the barcoded pooled raw sequencing data: From each sequenced unit (read pair), the cell of origin must be identified from a barcode, and the gene of origin must be identified from the sequence, while unique molecular identifiers (UMIs) allow us to remove duplicates from consideration. As the data from scRNA-seq experiments continue to grow exponentially, algorithms for gene expression quantification must equally continue to improve to keep computational demands feasible.

**Results:** We present Arcane 2.0, an alignment-free method for single cell gene expression quantification that supports data formats of several droplet-based scRNA-seq technologies, such as 10x Genomics or Drop-seq. Arcane 2.0 introduces a two-level gapped *k*-mer index that enables fast *k*-mer queries and reduces memory usage compared to the first version of Arcane. In comparison with Cell Ranger, alevin-fry and kallisto | bustools, we show that Arcane 2.0 is faster than existing methods with comparable memory requirements. Additionally, Arcane 2.0 supports splice-aware mapping, thus allowing its use for RNA velocity analysis.

**Availability and Implementation:** Arcane 2.0 is available at https://gitlab.com/rahmannlab/arcane.

## Introduction

Single-cell RNA sequencing (scRNA-seq) is a widely used technology to analyse the gene expression of thousands of single cells in parallel, which allows us to study cell heterogeneity, tumour progression, and cell differentiation at a large scale (Svensson et al., 2018; Jagadeesh et al., 2022; Tirosh and Suva, 2024). Before any downstream analysis can be performed, the first step is to create a cells × genes count matrix from the raw sequencing reads that quantifies how many times each gene was observed in each cell. For accurate gene expression quantification, the sequencing adapters of droplet-based protocols, such as 10x Genomics (Chromium), contain two tags: a cell-specific *barcode*, and a unique molecular identifier (*UMI*) (Zheng et al., 2017). The barcodes allow us to assign reads to a specific cell and the UMIs to remove PCR duplicates. Since barcodes and UMIs may contain errors from synthesis, PCR amplification, or sequencing errors, the sequenced barcodes and UMIs should be error-corrected. For correcting a specific barcode (UMI), typically its Hamming distances to all other barcodes (UMIs) are taken into account (Smith et al., 2017; He et al., 2022; Sullivan et al., 2025b).

The general workflow for accurate quantification of gene expression in scRNA-seq then consists of three main steps: (1) assigning each sequenced fragment to its cell of origin, using its error-corrected barcode, (2) identifying the gene of origin from the RNA/cDNA sequence of the fragment, (3) collapsing PCR duplicates into a single count, using error-corrected UMIs.

For gene mapping, alignment-based and alignment-free methods exist. For example, Cell Ranger and STARsolo perform splice-aware alignment to the reference genome (Zheng et al., 2017; Kaminow et al., 2021). Due to the time-consuming alignment-step, alignment-free methods, such as alevin-fry (Srivastava et al., 2019; He et al., 2022), kallisto | bustools (Melsted et al., 2019; Sullivan et al., 2025b), or Arcane (Zentgraf et al., 2026, our previous work) have been developed. Arcane focused on faster algorithms for error correction and gene mapping (Zentgraf et al., 2026) but was only applicable to data generated by 10x Genomics and had a higher memory footprint compared to other alignment-free methods. We therefore here improve upon Arcane in four major ways:

1. Arcane 2.0 supports data from other droplet-based scRNA-seq technologies, such as Drop-seq (Macosko et al., 2015).
2. Arcane 2.0 can compute spliced and unspliced gene counts separately, which can be used directly as input to RNA velocity methods such as scVelo (Bergen et al., 2020).
3. Arcane 2.0 is more memory frugal than Arcane due to a smaller index and streaming of intermediate results.
4. Arcane 2.0 is faster than Arcane due to several engineering improvements, such as streaming of intermediate results.

In the Methods section, we describe the improvements in more detail, in particular, the new index data structure of Arcane 2.0 and how we distinguish spliced and unspliced reads. In the Results section, we show that Arcane 2.0 is faster than existing methods with similar memory requirements and that the splice-aware mapping mode of Arcane 2.0 enables RNA velocity analysis.

## Methods

### Fundamental definitions

We consider nucleotide sequences over the DNA or RNA alphabet Σ = {*A, C, G, T*} (or Σ = {*A, C, G, U*} for RNA). A *k-mer* is a sequence of length *k* over Σ, i.e., an element of Σ^*k*^. For a sequence *s* ∈ Σ^*^ with |*s*| ≥ *k* (i.e., of any length at least *k*), a substring of length *k* is called a *k-mer of s*. A *k*-mer *x* can be encoded bijectively as a 2*k*-bit integer *enc*(*x*). Each nucleotide is encoded as a base-4 digit by two bits (`A` = (0)_4_ = (00)_2_, `C` = (1)_4_ = (01)_2_, `T` = (2)_4_ = (10)_2_ and `G` = (3)_4_ = (11)_2_). The encoding *enc*(*x*) for a *k*-mer *x* reads *x* as a binary number.

A *k*-mer is a contiguous substring of length *k*. Hence, a single variant (or sequencing error) in a read changes *k* consecutive *k*-mers. To be more tolerant against substitutions, previous alignment-free methods proposed to use gapped *k*-mers, also called spaced seeds, that consider *k* significant positions in a window of length *w*, which *k* out of the *w* positions are considered is specified by a mask defined as follows (Břinda et al., 2015; Zentgraf and Rahmann, 2025).

Given two integers *w* ≥ *k* ≥ 1, a (*k, w*)-*mask* is a string *µ* of length *w* over the alphabet {#, _} that contains exactly *k* times the character # and *w* − *k* times the character _. The positions marked # are called *significant*, and the positions marked _ are called *insignificant*. The pair (*k, w*) is called the *shape* of the mask. We require that the first and last position of a mask are significant.

The robustness against substitutions depends on the positions of the significant and insignificant positions, we hence choose the (31, 43) mask `####_#_##_###_#_###_###_###_#_###_##_#_####`, which guarantees at least four hits (and 51 covered positions) in a read of length 100 with at most three substitution differences (Zentgraf and Rahmann, 2025).

### Problem statement

Given raw sequencing reads from a droplet-based single cell technology, where each sequenced molecule corresponds to a triple (*b, u, s*) containing the sequenced barcode *b*, the unique molecular identifier (UMI) *u*, and a sequenced mRNA molecule (cDNA) *s*, the goal is to compute a cell × gene count matrix that contains for each sequenced cell (identified by the barcode *b*) the number of molecules (identified by *u*) mapping to each gene (identified by (pseudo-)mapping *s* to a splice-aware transcriptome reference). RNA velocity analysis (Bergen et al., 2020) requires the counts to be separated into two categories: *spliced* (mature mRNA) and *unspliced* (nascent mRNA). As assignment to *spliced* and *unspliced* is not always unambiguous, we output four count matrices: one for reads mapping to an exon, one for spliced reads, one for unspliced reads and one for ambiguous reads. Ambiguous reads contain contradictory information, e.g., one part (pseudo-)maps to an exon-exon junction and another part maps to an intron. The categories are defined in more detail below.

### Index creation of Arcane 2.0

For gene identification from RNA reads, Arcane 2.0 requires a species-specific gapped *k*-mer index that maps each gapped *k*-mer to the set of genes in which it occurs, in the following referred to as colour sets, where each colour corresponds to a gene. For each species, the index creation needs to be executed only once.

In this paper, we propose a two-level data structure to reduce the memory usage of Arcane, see Figure 1A for an overview of the index creation process.

**Fig. 1:**
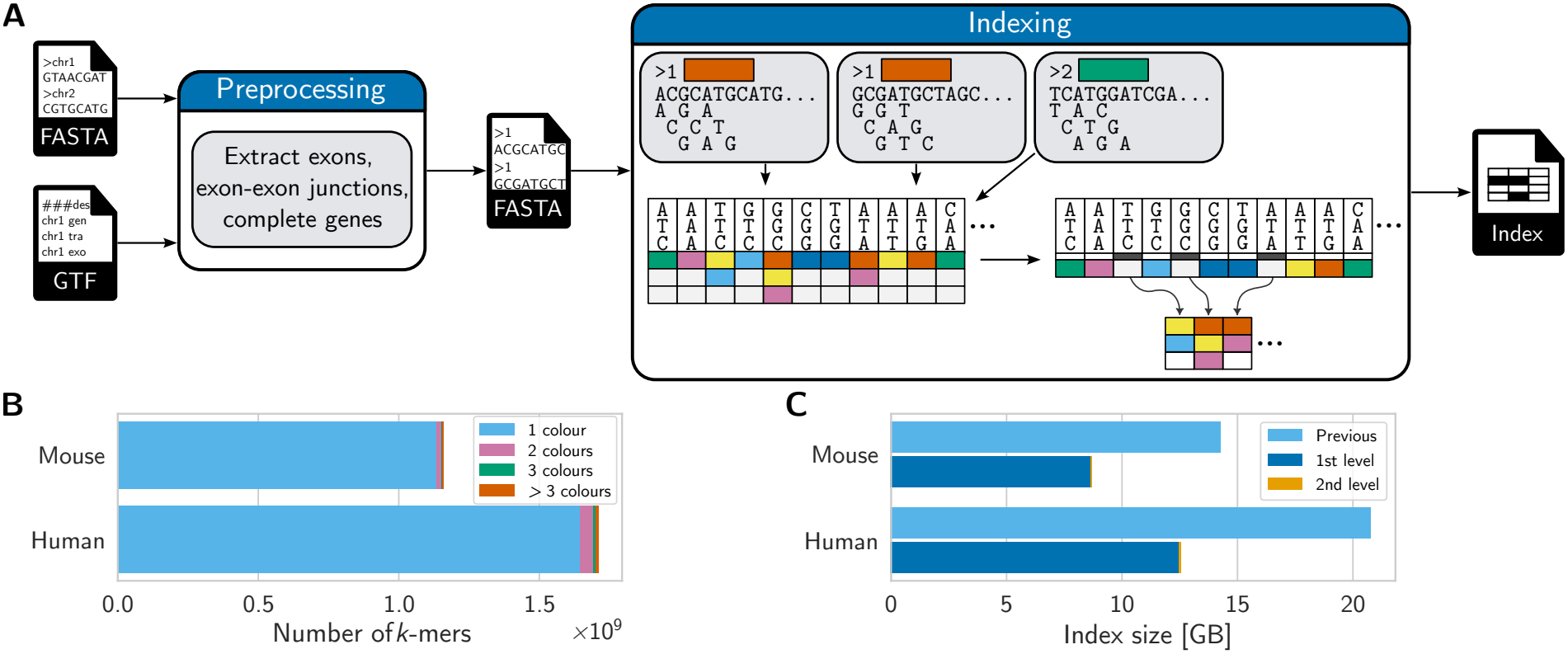
Overview of Arcane 2.0’s index. A For index construction, exons, exon-exon junctions and complete genes are extracted from the reference genome. We then build a gapped *k*-mer index that can store up to three colours. After computing colour information for the index, we create a two-level index data structure that stores either a single colour for all unique *k*-mers or a position in an auxiliary array for all non-unique *k*-mers. An extra bit (grey box) indicates whether a colour or a position is stored. B Number of unique (1 colour) and non-unique (*>* 1 colours) *k*-mers in the human and mouse index, showing that most *k*-mers have a single colour. C Human and mouse index size of Arcane (previous) and Arcane 2.0, which consist of the main hash table (1st level) and the auxiliary array (2nd level). The size of the 2nd level is negligible in contrast to the main hash table, e.g., 0.1 GB vs 12.5 GB for the human index.

In Arcane, we demonstrated that almost all genes are covered over 90% by *k*-mers with a maximum of three colours. We therefore decided to allocate up to three slots to store up to three colours for each *k*-mer. For a *k*-mer with fewer than three colours, the remaining slots remain empty (Zentgraf et al., 2026). Since most *k*-mers have only a single colour (see Figure 1B) or share the same colour set with other *k*-mers (they occur in the same genes), this approach is wasteful because the hash table contains many empty slots in the colour sets. We thus propose to only store a single colour in the main hash table and store an indirection to an auxiliary array for all *k*-mers with more than one colour. The advantage of this is that, for most *k*-mers, an additional indirection is not required, thus saving time while reducing the memory footprint of the hash table. More concretely, the first level is a (2, 4) bucketed Cuckoo hash table (Dietzfelbinger and Weidling, 2007) with double quotienting (Zentgraf and Rahmann, 2022) that stores for each gapped *k*-mer either a single colour (together with additional value information described below) or the position in the second level. Whether a colour or an index is stored is indicated by one extra bit. The second level is a plain bit array with arbitrary slot size, called auxiliary array below, that stores a colour set at each position. The slot size is set to the number of bits needed to store up to *c* colours, where *c* is defined by the user. This ensures that all positions require the same number of bits and can be easily indexed. Building this new index consists of four steps: (1) preprocessing of the FASTA and GTF files, (2) building the original index of Arcane storing up to *c* colours per gapped *k*-mer, (3) scanning the original index to collect *k*-mer colour statistics, and (4) building the two-level index based on the colour information from step 3 (see Figure 1A).

### Preprocessing

In the preprocessing step, the annotation from the GTF file is used to extract all exons and exon-exon junctions, as well as complete genes, from the provided FASTA file. The extracted sequences are then written to a new FASTA file, where the header corresponds to a numeric gene ID. In addition, the header stores the information if the sequence was extracted from an exon or an exon-exon junction. Given the shape (*k, w*) of a gapped *k*-mer mask, the extracted sequence for exon-exon junctions span *w* − 1 positions before and *w* − 1 positions after the exon-exon junction.

### Building the two-level index

Given this preprocessed FASTA file with gene ID headers, we first built the index of Arcane by inserting all gapped *k*-mers into a (2, 4)-bucketed Cuckoo hash table, which stores up to *c* colours for each gapped *k*-mer (Zentgraf et al., 2026). The hash table is subdivided into independent subtables (each subtable is a (2, 4)-bucketed Cuckoo hash table). Into which subtable a *k*-mer is inserted is determined using a random hash function.

We then scan the index and count for every subtable how many gapped *k*-mers are unique (i.e., have a single colour), how many gapped *k*-mers have at most *c* colours and how many distinct colour sets per subtable exist. Gapped *k*-mers with more than *c* colours are discarded for the final index. These statistics allow us to allocate the correct memory requirements for the two-level index build in the next step. As a key-value store, we create a (2, 4) bucketed Cuckoo hash table, where the gapped *k*-mers are the keys and the number of entries corresponds to the number of gapped *k*-mers with up to *c* colours. The number of entries in the auxiliary array corresponds to the number of distinct colour sets with more than one colour per subtable. The number of bits required to store the value is the maximum of the number of bits needed to store a single gene ID (16 bits suffice for mouse and human) and the number of bits needed to represent the highest index in the auxiliary array (the number of distinct colour sets per subtable). Using subtables has the advantage that the highest index is lower, so fewer bits are needed to store the positions in the auxiliary array. An extra bit is required to indicate whether a colour or an index is stored. Since the number of distinct colour sets is computed per subtable, the number of bits needed to store the position in the auxiliary array is less than previously needed to store up to three colours, e.g., 3 ·16 = 48 bits for the original index compared to max(16, 20) + 1 = 21 bits for the human index, where we need 16 bits to store a colour and 20 bits to store the positions in the auxiliary array. The index size of Arcane and of the first and second level of Arcane 2.0 is shown in Figure 1C (storing also additional value information described below). The second level needs a negligible amount of memory, while the first level dominates the memory requirements. Although the number of value bits is more than halved, the index size is reduced by less, since the number of bits required to store the keys remains the same.

To fill the two-level hash table, we re-insert all gapped *k*-mers with up to *c* colours into the new index by scanning the original index. For every *k*-mer with a single colour, the colour is copied to the new index. For every *k*-mer with more than one colour, the index indirection bit is set to 1. It is then checked whether the colour set was already inserted into the auxiliary array. If yes, the position of the colour set in the array is stored in the first level. If no, the colour set is first copied to the next free position in the auxiliary array and the value of the gapped *k*-mer is updated accordingly.

Since the index needs to be built only once per species, the higher memory requirement (the sum of both indices) for index construction is less relevant than the memory requirements for gene quantification. We use *c* = 3 colours in the evaluation below.

### Additional value information

We classify each gapped *k*-mer into one of three categories: strongly unique, weakly unique and non-unique. Unique *k*-mers occur only in one gene, i.e., have a single colour. If they have no Hamming-distance-one neighbour in the index with a colour set which is not a superset of the *k*-mers colour, the *k*-mer is called strongly unique, otherwise weakly unique. Weakly unique *k*-mers may change their colour if they contain a single base change, e.g. due to a sequencing error or single nucleotide variant, and are thus less robust for gene identification. All *k*-mers with more than one colour are called non-unique. Whether a *k*-mer is strongly or weakly unique is stored in the index using an additional bit in the value, called weak bit.

For splice-aware mapping, we store two additional bits together with each colour to decide whether a read originated from a spliced (mature) or unspliced (nascent) transcript. One bit encodes whether the gapped *k*-mer occurred in an exon of the gene, and the second bit stores whether the gapped *k*-mer occurred in an exon-exon junction. If both exon bit and exon-exon junction bit are not set, the gapped *k*-mer occured only in an intron of the gene. Whether these bits have to be set or not is encoded in the header of our generated FASTA file.

In contrast to the weak bit, the exon and exon-exon junction bit is not a property of the gapped *k*-mer only, but of the combination gapped *k*-mer and colour, and hence stored for each colour separately, see Figure 2A.

**Fig. 2:**
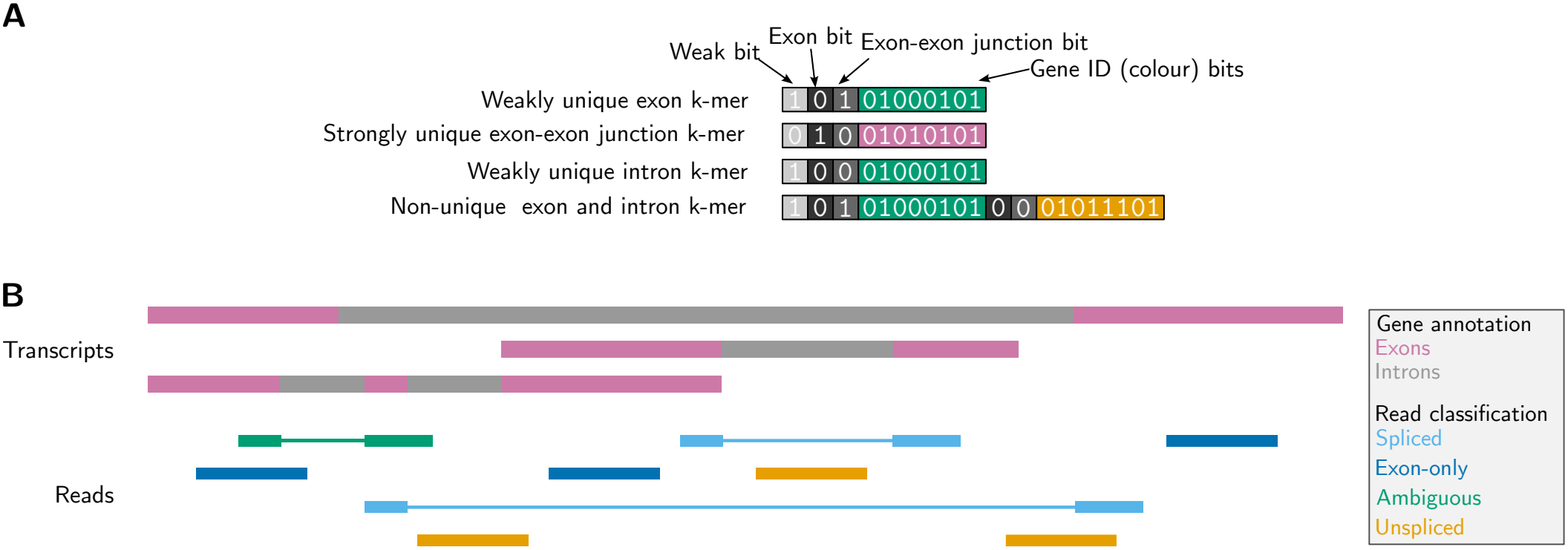
Splice-aware mapping with Arcane 2.0. A Gapped *k*-mer classification based on the weak bit (one bit per *k*-mer), exon bit and exon-exon junction bit (2 bits for each colour of the *k*-mer). B Arcane 2.0’s splice-state classification. Given all transcripts of a gene (here 3), a read is classified as *spliced*, if it contains at least on exon-exon junction, visualized by a thin line, and no intron *k*-mers. If a read contains at least one intron *k*-mer (and no exon-exon junction *k*-mers), it is classified as *unspliced*. Reads that contain only exon *k*-mers are classified as *exon-only*, the remaining reads are classified as *ambiguous*.

### Gene quantification steps

Gene quantification of droplet-based single-cell RNA sequencing data consists of three main steps: barcode correction, gene mapping, and UMI resolution. Conceptually, each sequenced molecule corresponds to a triple (*b, u, s*) containing the sequenced barcode *b*, the unique molecular identifier (UMI) *u*, and a sequenced mRNA molecule (cDNA) *s*. Due to amplification and sequencing errors, both barcode and UMIs have to be error-corrected for reliable gene quantification. Errors in the sequence *s* are considered by the mapping algorithm.

#### Barcode correction

The goal of barcode correction, is to correct all barcode *b* with a sequencing error to a correct barcode and to remove empty droplets. For 10x Genomics, a positive list with valid barcode exist. We can thus correct a barcode *b*, that is not on the list, to a valid barcode *b*^*′*^ if *b* and *b*^*′*^ have a Hamming distance of 1 (Zentgraf et al., 2026). Afterwards, empty droplets can be removed based on their read counts using the knee-method (Smith et al., 2017) or user-defined thresholds on the number of cells or minimum number of reads.

Since other technologies, such as Drop-seq (Macosko et al., 2015), do not provide a list of valid barcodes, we first have to generate a positive list for the sample before correcting Hamming-distance-1 neighbours. Assuming that barcodes with many assigned reads have a high probability of being correct, Arcane 2.0 allows generating a positive list based on one of the following criteria:

- the *knee* in the cumulative distribution function (Smith et al., 2017),
- the top *n* barcodes with the highest count,
- all barcodes with a read count above a user-defined threshold.

The generated list of barcodes is then used as the positive list, and we correct the incorrect barcodes (not on the generated list) with a Hamming-distance-one neighbour on the generated list using the algorithms and data structures described in Zentgraf et al. (2026).^1^.

The 2-bit encoded error-corrected barcode and UMI sequences are written to a temporary file.

#### Gene mapping

The input for the mapping step comprises the 2-bit encoded barcode and UMI sequences, as well as the sequenced reads *s*. It outputs an array that stores (UMI, gene ID)-pairs per barcode (see Implementation details).

Given a sequenced read *s*, we query all gapped *k*-mers of *s* in the index and store the colour information. The (up to *c*) colours (gene IDs) of a non-unique *k*-mer are counted with weight 1, the colour of a weakly unique *k*-mer with weight 3, and the colour of a strongly unique *k*-mer with weight 5. If the weighted count of the most frequent colour is at least two higher than the count of all other colours, the read is assigned to this colour (gene ID).

For splice-aware gene mapping, Arcane 2.0 distinguishes four categories: exon-only, spliced, unspliced, and ambiguous (intermediate). After assigning the read to a gene, we consider the exon and exon-exon junction bits. If all gapped *k*-mers that support the assigned gene, have the exon bit set for this gene, we assign it to the *exon-only* class (since we have no information whether it is spliced or unspliced). If at least one entry has the exon-exon junction bit set and all other entries have the exon-bit set, then it is assigned to the *spliced* class. If no entry has the exon-exon junction bit set and at least one has also not the exon-bit set, it is assigned to the *unspliced* class. Otherwise, the read is assigned to the *ambiguous* or intermediate class (i.e., it has both intron *k*-mers and exon-exon junction *k*-mers). Figure 2B shows how reads are classified depending on where they map to the annotated transcripts. If a read maps to an exon that is included in one transcript but excluded in another (by splicing), there are two options how it could be classified. If the read originated from the first transcript, which includes the exon, it should be classified as an exon-only read. If the read originated from the second transcript, which excludes the exon, it should be classified as unspliced since the region is removed during splicing. This cannot be distinguished. We classify the read as exon-only, since we labelled these *k*-mers as exon *k*-mers during index construction. For a different gene, the same *k*-mer can be labelled as exon, exon-exon junction or intron *k*-mer simultaneously, since the information is linked to the colours of the *k*-mers and not only the *k*-mer.

#### UMI resolution

The UMI resolution algorithms is the same as in Arcane. For each barcode individually, we collapse PCR duplicates by first searching for connected components in a graph, where each node corresponds to a UMI sequence *u* and two nodes are connected by an edge if the UMIs *u* and *u*^*′*^ have a Hamming distance of one. For each UMI *u*, we count the frequency of the genes with this UMI. We typically observe one gene per UMI, but sequencing errors can lead to wrong mapping results (spurious gene for a UMI). In addition, UMI collision can cause different molecules to share the same UMI (both genes should be counted).

Assuming an average UMI count of 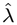, the *network* mode described in Zentgraf et al. (2026), increments the count of the gene for all UMI-gene combinations with a count ≥ 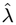. If within a connected component, a gene does not reach this threshold for any UMI individually, the gene is incremented once for the component.

In the splice-aware mode, if for a gene several different UMIs are collapsed into one count, the splice-state has to be adjusted. If they all have the same splice state, the combined splice state remains the one recorded. If the splice states contradict each other, the following rules apply: *exon-only* and *spliced* changes to *spliced*; *exon-only* and *unspliced* changes to *unspliced*; all other combinations change to *ambiguous*.

### Implementation details

Arcane 2.0 is implemented as a workflow-friendly command-line tool in Python using numba (Lam et al., 2015) to just-in-time compile the code.

#### Parallelization

Barcode correction is parallelized over files. The 2-bit encoded error-corrected barcode and UMI sequences are written to a new temporary file that is part of the input for the mapping step.

The mapping step of Arcane 2.0 is parallelized using a producer-consumer principle using volatile `ready-to-read` and `ready-to-write` flags for buffered communication using *reader, mapper* and *writer threads*. A dedicated reader thread (producer, several if reads are split into several files), reads corrected barcodes, UMIs and cDNA sequences and writes them to several buffers. Full buffers are flagged as `ready-to-read` and consumed by several mapping threads and marked as `ready-to-write` after the mapping threads are finished with the buffer. After a read has been mapped, the mapping thread writes the barcode, UMI and gene ID to one of its output buffers. Full output buffers produced by the mapper threads are consumed by a single writer thread. During barcode correction we count how many reads belong to each valid barcode. The writer thread can thus manage an array, where each barcode has its own segment. The writer thread inserts the (UMI, gene ID)-pairs to the correct barcode segments. Rather than holding the entire output array in main memory, write operations perform memory-mapped file I/O (`mmap`).

During UMI resolution, the (UMI, gene ID)-array is read using `mmap` for all barcode segments. The UMI resolution algorithm is independent for each cell, and thus can be parallelised over the cells. Once all the gene counts for a cell have been determined, the main thread writes the cell’s gene counts to a file in sparse matrix format.

#### Pipelining

We pipeline gene mapping for all sequences *s* in a buffer. First, we compute for all sequences *s* its (gapped) *k*-mers *x*_1_, *x*_2_, *x*_3_, … and query the colours of all *k*-mers in our index. During the query of the *k*-mer *x*_*i*_, we already precompute the memory locations of *x*_*i*+8_ and use the LLVM `prefetch` intrinsic to load the memory locations into the cache to reduce the number of cache misses during queries.

## Results

We evaluate gene quantification accuracy and resource usage of Arcane 2.0, Arcane (commit `76fde1ea`), Cell Ranger (version 10.0.0), kallisto | bustools (version 0.30.2) and alevin-fry (version 0.18.3) using the simpleaf wrapper (version 0.30.0) (He and Patro, 2023) on simulated data, 10x Genomics Chromium (v2–v4) human and mouse datasets, and one mouse retina Drop-seq datasets. We used the default parameters for all tools. For gene counts separated by splice state, the mapping mode of Arcane 2.0 was set to `splice-aware`, the USA mode was used for alevin-fry, and `--nac` for kallisto | bustools. We provided the same reference and GTF annotation from Cell Ranger to all tools. For Arcane 2.0, we used the (31, 43) mask `####_#_##_###_#_###_###_###_#_###_##_#_####` to build the human and mouse index and set the maximum number of colours to *c* = 3.

Benchmarks were run on an Ubuntu (24.04 LTS) server with two AMD EPYC 9534 64-Core Processors, 1.5 TB of 4800-MHz DDR5 memory, and a KIOXIA CD8P SSD. Running time and maximum memory usage were measured using `/usr/bin/time -v`.

### Simulation

We first compared the gene quantification accuracy and the proportion of spliced and unspliced counts of the different methods on simulated data. We use the filtered Cell Ranger count matrix of the 10x human PBMC (5k, v3) dataset as ground truth (containing only valid barcodes). For every non-zero count *y* in the matrix, we simulate *y* reads for this gene in the respective barcode choosing a random transcript (or intron) and a random start position. Given a user-defined splice-proportions of *p*, the read is simulated with a probability of *p* from a spliced transcript or with probability (1 − *p*) from an intron region. Hence, spliced reads can either map to a single exon or different exons and exon-exon junctions. All unspliced reads map to an intron. We than add sequencing errors with a probability of 0.1% to barcodes, UMIs, and gene sequences. We use the root mean square deviation (RMSD) as an error measure. The RMSD between the ground truth matrix *M* ^*′*^ and the estimated matrix *M* of shape *n* × *m* after ensuring same barcode and gene order is defined as 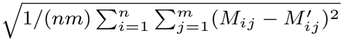.

All alignment-free methods have a higher accuracy for the data simulated with spliced transcripts-only compared to the data simulated from intron regions only. Cell Ranger has a lower RMSD on the intron-only data of 0.054 compared to approximately 3 for the alignment-free methods. kallisto | bustools has the highest error on all three simulated datasets. Arcane 2.0, alevin-fry and Cell Ranger have a lower error on the transcripts-only and 60% transcripts and 40% introns data (60 / 40), with the error of Arcane 2.0 slightly higher. For example, 0.287 for Arcane 2.0 compared to 0.153 for alevin-fry, 0.197 for Cell Ranger and 1.656 for kallisto | bustools on the mixed dataset, see Table 1.

**Table 1.**
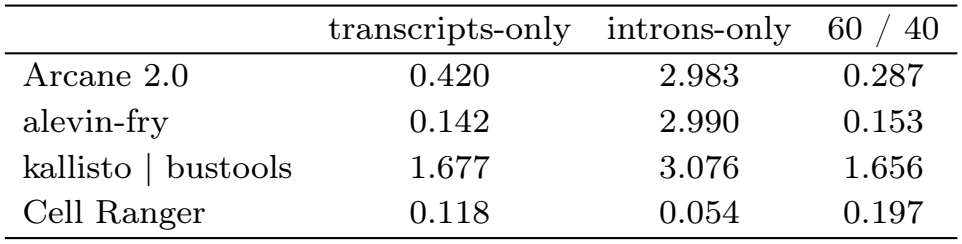
RMSD for data simulated from a human count matrix with a sequencing error probability of 0.1%.

|  | transcripts-only | introns-only | 60 / 40 |
|---|---|---|---|
| Arcane 2.0 | 0.420 | 2.983 | 0.287 |
| alevin-fry | 0.142 | 2.990 | 0.153 |
| kallisto \| bustools | 1.677 | 3.076 | 1.656 |
| Cell Ranger | 0.118 | 0.054 | 0.197 |

Arcane 2.0 classifies counts into four categories: exon-only, spliced, ambiguous and unspliced; alevin-fry and kallisto | bustools in three categories: spliced, unspliced and ambiguous. Cell Ranger outputs no counts separated by splice state, but outputs information on percentage of reads mapping to transcripts (considered spliced) and intron regions (considered unspliced). The assignment to the ambiguous (and exon-only) class of Arcane 2.0, alevin-fry and kallisto | bustools are based on different underlying assumptions. Arcane 2.0 classifies reads that map to one exon as exon-only, while kallisto | bustools classifies them as ambiguous (Sullivan et al., 2025a). Therefore, the ambiguous class of Arcane 2.0 and kallisto | bustools have similar proportions. By contrast, alevin-fry classifies them as spliced and only assigns reads to the ambiguous class if both spliced and unspliced targets are among the most frequent targets of a gene during UMI resolution (He et al., 2022). The ambiguous class of Arcane 2.0 is only assigned if the reads contain contradicting information (both exon-exon junction *k*-mers and intron *k*-mers). Cell Ranger only report spliced and unspliced, where reads that map to a single exon are considered spliced.

Figure 3A shows the reported splice proportions. For the reads simulated only from spliced transcripts, Arcane 2.0 correctly classifies them as exon-only or spliced and Cell Ranger as spliced (Cell Ranger has only two categories: spliced and unspliced). Both alevin-fry and kallisto | bustools assign the reads to spliced and ambiguous, where alevin-fry has a lower proportion of ambiguous and a higher proportion of spliced compared to kallisto | bustools. The simulation containing only reads of intron regions, are correctly assigned to the unspliced class by all methods and for 60% spliced and 40% intron regions, all methods have roughly 60% of unspliced counts and the rest is distributed among spliced and exon-only for Arcane 2.0, and spliced and ambiguous for kallisto | bustools and alevin-fry.

**Fig. 3:**
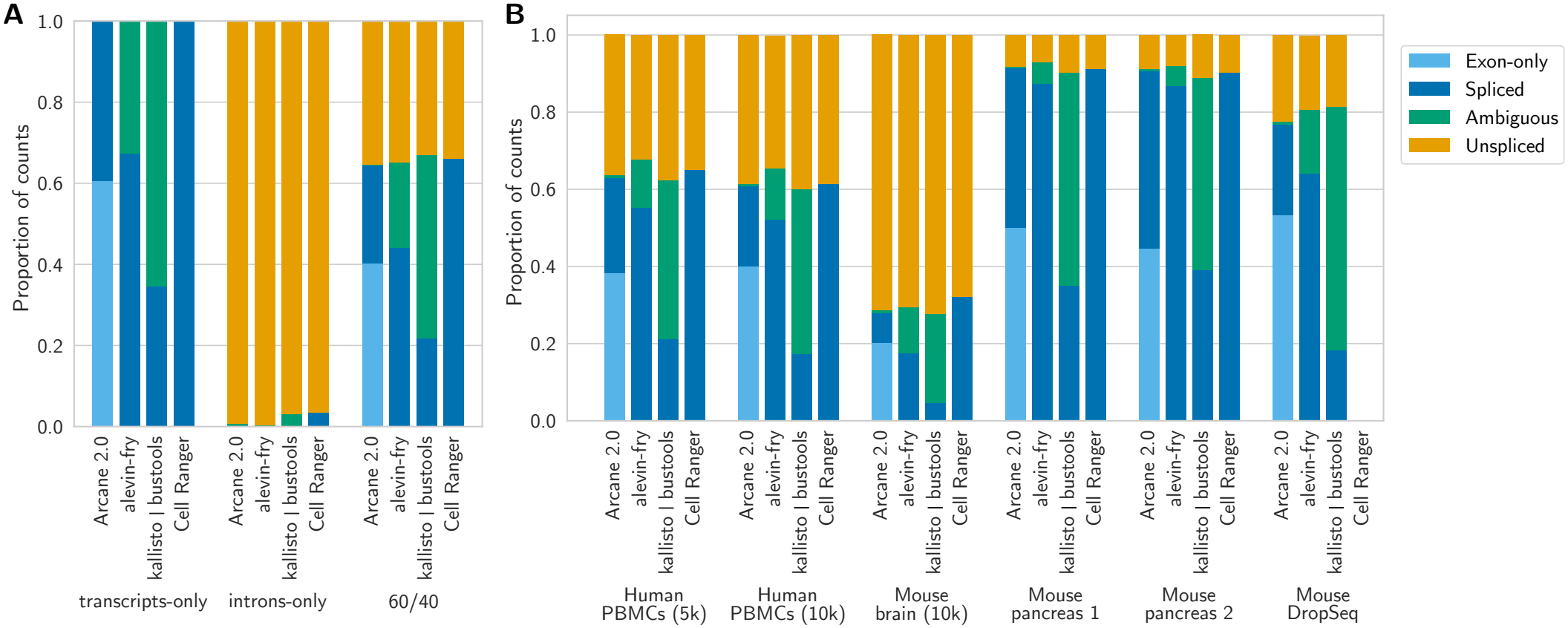
Comparison of splice proportions among methods on simulated (A) and real data (B). Arcane 2.0 classifies counts into four categories: exon-only, spliced, ambiguous and unspliced; alevin-fry and kallisto | bustools in three categories: spliced, unspliced and ambiguos. Cell Ranger outputs no counts separated by splice state, but outputs information on percentage of reads mapping to transcripts (considered spliced) and intron regions (considered unspliced). Cell Ranger cannot be applied to Drop-seq data and hence no splice proportions are available for the mouse Drop-seq dataset.

### Splice proportions and RNA velocity analysis

We next compared the splice proportions of Arcane 2.0 with those reported by alevin-fry, kallisto | bustools and Cell Ranger on real data. Overall all methods report similar proportions of unspliced counts and summed counts of exon-only and spliced for Arcane 2.0 and spliced and ambiguous for alevin-fry and kallisto | bustools, see Figure 3B. Similarly to the simulated data, the exon-only category of Arcane 2.0 and the ambiguous category of kallisto | bustools have similar proportions, whereas alevin-fry assigns most counts to its spliced category. The sum of the spliced and ambiguous counts of alevin-fry is slightly higher than that of all other methods, suggesting that some of these counts should be categorised as unspliced.

The splice proportions of Arcane 2.0 can be used to estimate RNA velocity, shown in Figure 4 for the 10x human PBMC (10k, v3) dataset. RNA velocity was computed using scVelo (version 0.3.4) (Bergen et al., 2020), UMAPs and Leiden clusters were computed using scanpy (version 1.12.4) (Wolf et al., 2018). Under the assumption that the data contains more spliced than unspliced reads, it is common to sum spliced and ambiguous (or exon-only for Arcane 2.0) reads for RNA velocity analysis (He et al., 2022). However, estimated velocity strongly differs whether those counts are included or not. We therefore show both the RNA velocity using the spliced and unspliced category only (Figure 4A) and after combining the exon-only and spliced counts (Figure 4B). In particular for clusters 0, 6 and 7, which counts are combined changes the strength and direction of the estimated RNA velocity. When the exon-only class is excluded from RNA velocity, the top three velocity-driving genes contain several cells with only unspliced counts. Including the exon-only class leads to spliced and unspliced counts in all cells. The velocity analysis for the other methods is provided in the Supplement.

**Fig. 4:**
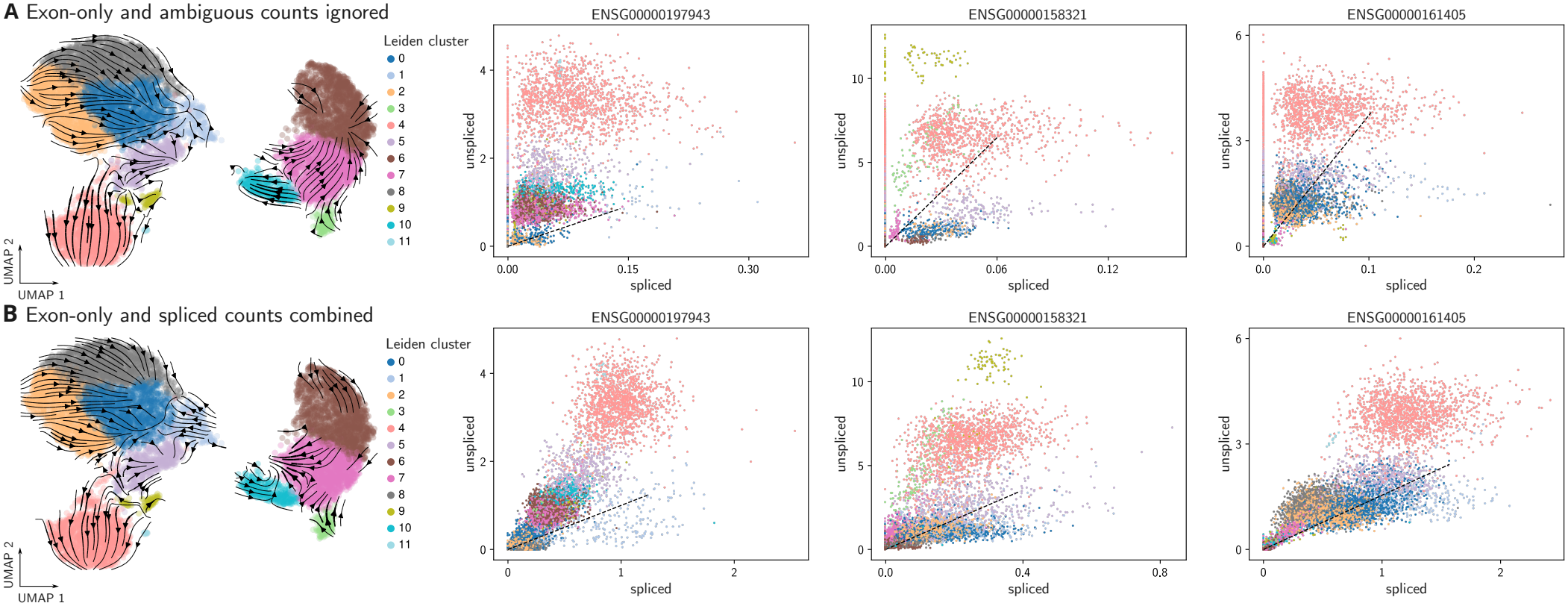
Velocity analysis for the 10x human PBMC (10k, v3) data using the gene quantification matrix of Arcane 2.0. The velocity was estimated using scVelo, showing the UMAP (coloured by Leiden clusters) with velocity streams and smoothed spliced and unspliced abundances per cell for the top three velocity driving genes. The top three genes were selected using the `rank_velocity_genes` function of scVelo. A The spliced and unspliced categories are used for velocity analysis. B The exon-only and spliced categories are summed for the spliced category.

Since Arcane 2.0 distributes the counts into four categories, we recommend discarding ambiguous counts, summing spliced and exon-only counts for the spliced category and using the unspliced counts for the unspliced category. For datasets where the assumption that most reads are from spliced transcripts is not met, we recommend probabilistically distributing the exon-only reads based on the proportion of spliced and unspliced reads per gene. Unlike alevin-fry and kallisto | bustools, Arcane 2.0 enables the distinction between true ambiguous reads (or intermediate reads under the assumption that the molecule was partially spliced) and exon-only reads for which no decision can be made based on mapping alone.

### Runtime and memory usage

Figure 5 shows the wall clock running times and memory usage of Arcane 2.0, Arcane, Cell Ranger, kallisto | bustools and alevin-fry using 16-threads. All FASTQ files are gzip compressed. Cell Ranger and Arcane do not support Drop-seq data.

**Fig. 5:**
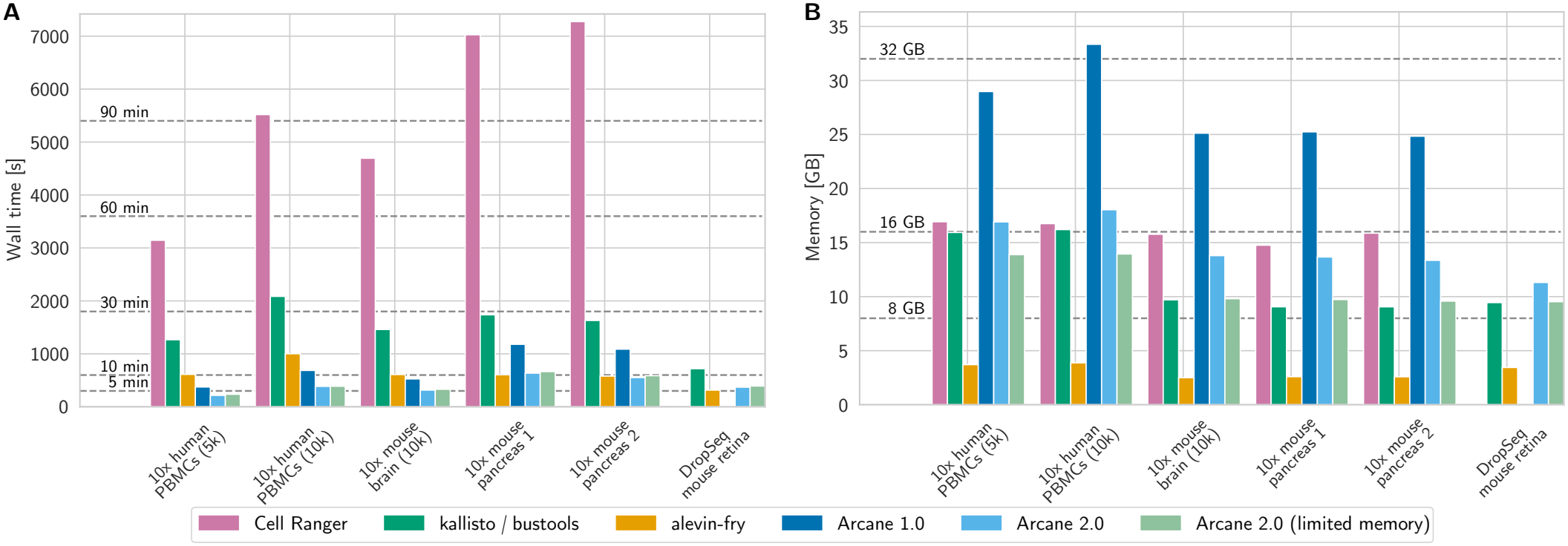
Comparison of computational efficiency. A Runtime and B memory requirements of the different methods on several human and mouse datasets generated with 10x Genomics and Drop-seq. Cell Ranger and Arcane do not support Drop-seq data. The raw reads of the 10x human PBMC (5k, v3) and 10x mouse brain (v4) datasets are split into four lanes, the 10x human PBMC (10k, v3) into two lanes and the other datasets are not split into lanes (one FASTQ file for barcode and UMI and one FASTQ files with sequenced reads).

On all four datasets, Cell Ranger is the slowest method, taking between 52 min and 2 hours. By contrast, all the alignment-free methods are faster, with kallisto | bustools being the slowest of them. Arcane 2.0 is up to two times faster than its predecessor Arcane, taking between 4 min and 11 min on all datasets. On the 10x human PBMC (5k, v3), 10x human PBMC (10k, v3) and 10x mouse brain (v4) datasets, Arcane 2.0 is up to 2.8 times faster than alevin-fry. On the 10x mouse pancreas 1 (v2), 10x mouse pancreas 2 (v2) and Drop-seq mouse retina data, alevin-fry and Arcane take a similar amount of time. In contrast to the other datasets, these datasets are not split into several lanes. This means that the barcode correction of Arcane 2.0 is not parallelized and that we only have one reader thread during mapping, causing a slower decompression.

Cell Ranger requires approximately 16 GB on all datasets. For the alignment-free tools, the memory usage is dominated by the *k*-mer index. Hence, Arcane 2.0, alevin-fry and kallisto | bustools require more memory on the three human datasets compared to the mouse dataset. By far the most memory-frugal method is alevin-fry because of its compact minimizer-based *k*-mer index. It needs under 4 GB on all datasets. On the evaluated datasets, kallisto | bustools requires approximately 16 GB for each human dataset and up to 9.7 GB on the mouse datasets. Arcane has the highest memory footprint among all methods, up to 33 GB, and the memory usage increases with sequencing depth. This is improved in Arcane 2.0. Due to the smaller two-level index, the index has a similar size to the index of kallisto | bustools. In addition, streaming and memory mapped file I/O, makes the memory requirements of Arcane 2.0 independent of the sequencing depth. However, for memory mapped file I/O only the touched file regions remain in RAM and are counted by `/usr/bin/time -v`, but can be dropped at any time under memory pressure. Thus, for a more realistic view on the memory usage, we restricted the allowed memory and again measured runtime and memory usage (shown in the plot as Arcane 2.0 (limited memory)). This shows that Arcane 2.0 can be run needing below 14 GB on all human datasets and below 10 GB on all mouse datasets, see Figure 5B.

Overall, Arcane 2.0 has similar memory requirements to Cell Ranger and kallisto | bustools, while being significantly faster than Cell Ranger and kallisto | bustools and up to 2.8 times faster than alevin-fry.

## Discussion

We have presented Arcane 2.0, an alignment-free method for gene quantification of droplet-based scRNA-seq data, such as 10x Genomics or Drop-seq data. Arcane 2.0 advances upon its predecessor in several ways. First, Arcane 2.0 is faster and more memory frugal. The gapped *k*-mer index of Arcane 2.0 uses a two-level index data structure that stores a single colour for all unqiue *k*-mers, which constitute most *k*-mers of the transcriptome. For all non-unqiue *k*-mers, an indirection to an auxiliary array is stored (second level), which stores colour sets of up to *c* colours at each position. While the maximum number of colours can be specified, typically up to three colours are sufficient for accurate gene quantification. Since most *k*-mers need no indirection, the two-level index allows fast lookups. This idea makes Arcane 2.0 up to 14.8× faster than Cell Ranger, 6.6× faster than kallisto | bustools and up to 2.8× faster than alevin-fry while having similar memory requirements as Cell Ranger and kallisto | bustools.

In addition, Arcane 2.0 enables RNA velocity analysis by optionally dividing the counts into four categories: spliced, unspliced, exon-only and ambiguous. Since previous analysis have indicated that the handling of ambiguous counts, mainly including reads that map to a single exon, alter the results of RNA velocity, Arcane 2.0 reports a more fine-grained classification into four instead of the three common categories (spliced, unspliced, and ambiguous). This allows to only discard ambiguous reads with contradicting information, e.g., from molecules that were not fully spliced and therefore map to both an exon-exon junction and an intron region. Summing the exon-only and spliced category results in comparable splice proportions to those of kallisto | bustools and Cell Ranger. Alternatively reassigning the exon-only reads to the spliced and unspliced category based on the proportions of each gene may lead to more accurate RNA velocity estimates, particularly for datasets with a high proportion of unspliced counts.

In future work, the index of Arcane 2.0 could be further optimized by combining the current index with the concept of minimizers. As a sampling technique, this would reduce the memory requirements even further. Alternatively, minimizers could be used to hash consecutive *k*-mers to adjacent memory locations, thereby reducing cache misses during lookups.

## Data and code availability

Source code of Arcane 2.0, source code for the simulation and workflows to reproduce the results of this study are available at https://gitlab.com/rahmannlab/arcane (commit 37709ff8). Arcane 2.0 is also available as a PyPi https://pypi.org/project/sc-arcane/) and Bioconda (https://anaconda.org/bioconda/arcane) package (version 2.0.0).

Data is publicly available from the 10x Genomics website (https://cg.10xgenomics.com/samples/cell-exp/3.0.2/5k_pbmc_v3/5k_pbmc_v3_fastqs.tar, https://cg.10xgenomics.com/samples/cell-exp/3.0.0/pbmc_10k_v3/pbmc_10k_v3_fastqs.tar, https://s3-us-west-2.amazonaws.com/10x.files/samples/cell-exp/8.0.0/10k_Mouse_Brain_CNIK_3p_gemx_Multiplex/10k_Mouse_Brain_CNIK_3p_gemx_Multiplex_fastqs.tar) and the Sequence Read Archive (SRA) (accessions SRR9201792, SRR9201791, and SRR1853178).

## Author contributions

J.E.S. and J.Z. developed and engineered the method. J.E.S. implemented the improvements in Arcane 2.0 and performed the evaluation. J.E.S. wrote the paper. All authors read and revised the paper.

## Footnotes

1 Without the 10x Genomics positive list, the knee method retains fewer than 0.1% barcodes that are not on the 10x Genomics positive list across all evaluated datasets.

