## Supplement for "Arcane 2.0: Fast single cell gene expression quantification using a two-level gapped *k*-mer index"

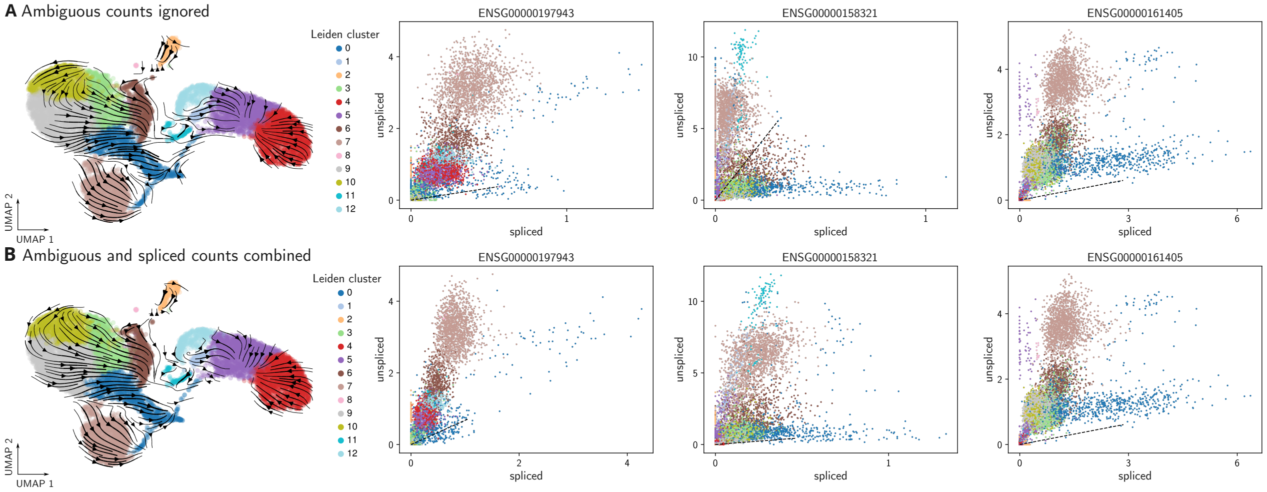



Figure 1: Velocity analysis using the Cell Ranger matrix (10k human PBMCs). The proportion of spliced and unspliced counts was estimated with velocyto (version 0.17.17)[1]. The velocity was estimated using scVelo, showing the UMAP (coloured by Leiden clusters) with velocity streams and smoothed spliced and unspliced abundances per cell for three genes. The genes are the same as shown for Arcane 2.0 in the main manuscript. **A** Only spliced and unspliced categories are considered. **B** Ambiguous and spliced categories are summed for the spliced category.

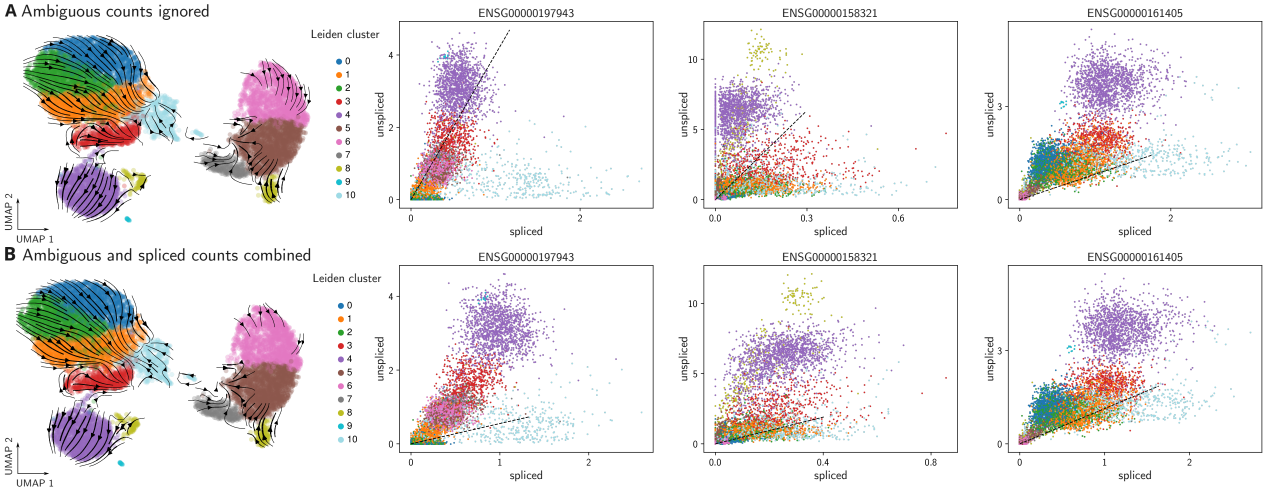



Figure 2: Velocity analysis using the alevin-fry matrix (10k human PBMCs). Velocity was estimated using scVelo, showing the UMAP (coloured by Leiden clusters) with velocity streams and smoothed spliced and unspliced abundances per cell for three genes. The genes are the same as shown for Arcane 2.0 in the main manuscript. **A** Only spliced and unspliced categories are considered. **B** Ambiguous and spliced categories are summed for the spliced category.

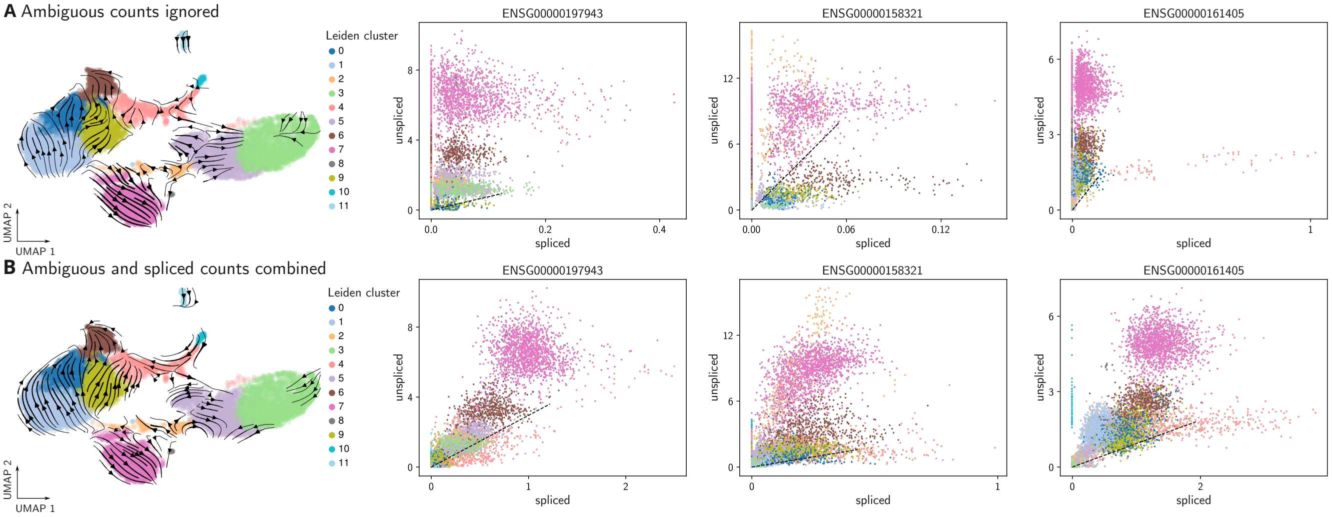


Figure 3: Velocity analysis using the kallisto | bustools matrix (10k human PBMCs). Velocity was estimated using scVelo, showing the UMAP (coloured by Leiden clusters) with velocity streams and smoothed spliced and unspliced abundances per cell for three genes. The genes are the same as shown for Arcane 2.0 in the main manuscript. **A** Only spliced and unspliced categories are considered. **B** Ambiguous and spliced categories are summed for the spliced category.
